# PeakSig: a web server for genomic interval enrichment and locus-level regulatory annotation

**DOI:** 10.64898/2026.12.16.774452

**Authors:** Alexandra Á. Benő, Kolos Nemes, Nada Orsulics, Bence Gatyás, Petronella Goór-Topolcsányi, Éva Magó, Nikolett Szabó, András Vágner, Gabriella Mihalekné Fűr, Sándor Spisák, Lőrinc Pongor

## Abstract

Epigenomic profiling generates large collections of regulatory genomic intervals, whose biological interpretation can benefit from comparisons with tissue- and cell-type-specific reference datasets. The growing number and diversity of available epigenomic datasets create a need for efficient approaches that connect genomic interval overlaps with interpretable regulatory patterns. We present PeakSig, a web server for genomic interval enrichment, multi-sample pattern discovery and locus-level regulatory annotation. PeakSig accepts genomic intervals, gene lists and processed peak-by-sample matrices and provides access to 39,846 reference tracks across 11 human hg38 collections. Its BEDXP2 index uses genomic bins to retrieve candidate tracks and original coordinates to compute exact overlaps. Users can annotate groups of regions with shared accessibility patterns, compare locus overlaps between selected reference-track cohorts and inspect the individual loci and tracks that support enrichment results. We illustrate this workflow through three applications involving lung tumor accessibility patterns, concordance between labelled normal-lung cell populations and independent reference atlases, and tissue-context annotation of prostate cancer risk loci. PeakSig is freely available at https://peaksig.hcemm.eu/.

**Key Points:**

- PeakSig enables rapid genomic interval enrichment and exact overlap analysis against 39,846 annotated reference tracks across 11 human hg38 collections.
- The web server integrates multi-sample accessibility-pattern discovery, reference enrichment and interactive locus-by-track overlap matrices.
- Supervised comparisons of reference-track cohorts enable tissue-specific locus prioritization and transcription factor co-localization analysis, as demonstrated using lung accessibility profiles and prostate cancer risk loci.

**Graphical abstract:** 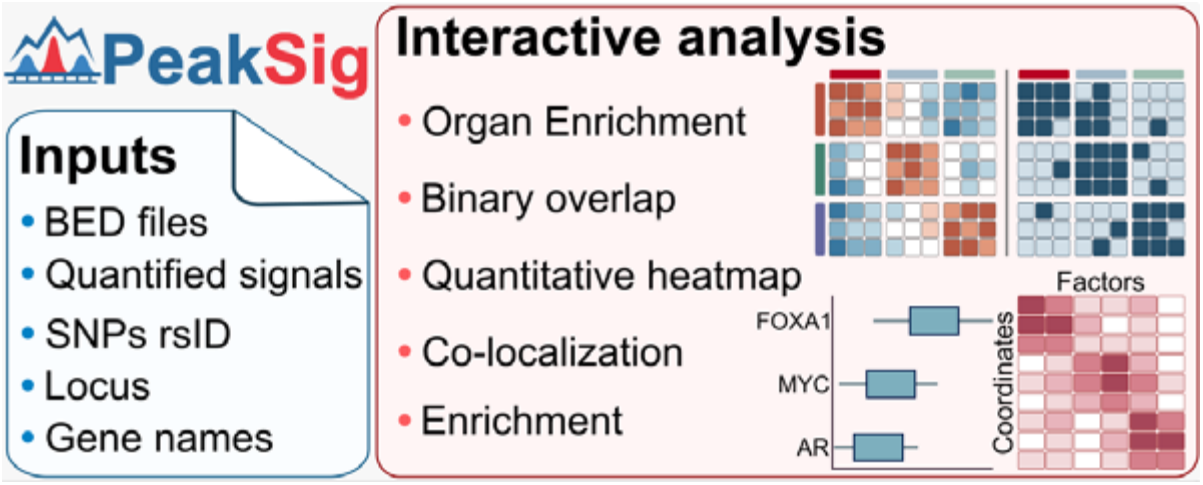

PeakSig inputs and analysis types

## Introduction

High-throughput assays such as ATAC-seq and ChIP-seq identify thousands of genomic regions associated with chromatin accessibility, histone modifications or transcription factor binding. Single-cell assays further resolve these profiles by cell type and state. Interpreting the resulting regions remains challenging because distal regulatory elements can act far from their nearest gene. Genomic-region enrichment provides a complementary approach by testing for preferential overlap with annotated regions from resources such as ENCODE, Cistrome, ChIP-Atlas and cell-type-specific accessibility atlases (1–6).

Several computational tools facilitate the interpretation of genomic intervals through complementary approaches. BEDTools provides interval intersection, while GIGGLE and IGD enable indexed interval searches (7–9). LOLA supports reference-set enrichment, ReMapEnrich provides permutation-based enrichment using regulatory peak catalogues, and GREAT supports functional annotation of genomic regions (10–12). More recently, RegRegSEA introduced rank-based regulatory region-set enrichment for differential epigenomic profiles (13). Web-based resources further extend these capabilities: Cistrome supports gene-, interval- and peak-set-based queries (2, 14, 15), whereas LOLAweb and ChIP-Atlas allow enrichment analyses using user-defined background regions (3, 16). Beyond individual peak-set enrichment, multi-sample analyses can benefit from identifying recurrent accessibility patterns and examining the individual loci and reference tracks underlying their regulatory signatures. Similarly, comparisons across tissue-specific epigenomic datasets can help prioritize relevant regulatory contexts for disease-associated loci, including those identified through prostate cancer GWAS (17).

Here, we present PeakSig, a web server integrating genomic interval enrichment, multi-sample pattern discovery and locus-level regulatory annotation. While existing tools provide complementary approaches to these tasks, PeakSig combines them within a unified, annotation-aware workflow (**Supplementary Table S1**). Its memory-mapped BEDXP2 index retrieves candidate reference tracks through genomic bins and computes exact overlaps using the original interval coordinates. PeakSig connects enrichment results and accessibility patterns with interactive locus-by-track matrices, allowing users to examine the individual genomic regions and reference tracks underlying regulatory signatures. In addition, supervised comparisons of user-defined reference-track cohorts enable the prioritization of loci based on their relative overlap frequencies across biological contexts. We demonstrate these capabilities through analyses of lung tumor accessibility patterns, labelled normal-lung cell populations and prostate cancer risk loci.

## Materials and Methods

### PeakSig implementation and input data

PeakSig was developed as a downstream genomic-region enrichment and annotation framework. It assumes that submitted regions or matrices have undergone appropriate upstream quality control, normalization, peak calling and, where applicable, differential-accessibility testing. PeakSig does not process sequencing reads or perform replicate-aware differential analysis.

The computational backend was written in Rust, with memory-mapped database access and Rayon-based parallel execution. The web application was implemented in Python 3.12 using Streamlit 1.66.0. Data processing and statistical analyses used pandas, NumPy, SciPy, scikit-learn and statsmodels, and interactive visualizations were generated using Plotly. Larger heatmaps are drawn with static heatmaps using TileSig (v0.1.3) (18).

PeakSig accepts BED, narrowPeak and broadPeak files, gene lists, and binary or quantitative peak-by-sample matrices. BED coordinates are interpreted as 0-based, half-open intervals. Uploaded files are checked for valid coordinates, duplicate and overlapping intervals, sort order and chromosome content. All reference collections used in this study were indexed against human hg38.

### Reference collections

Reference collections included ENCODE histone-modification, transcription-factor and chromatin-accessibility tracks (1); Cistrome transcription-factor, histone and accessibility collections (2); CATlas human enhancers (4); TCGA ATAC-seq profiles (5); fetal-lung accessibility profiles (6); NCI-60 histone-modification profiles (19); and SCLC H3K27ac profiles. For the NCI-60 and SCLC ChIP-seq collections (19–21), FASTQ files were downloaded from GEO and aligned to hg38 using BWA-MEM (22). Alignments were coordinate-sorted with SAMtools (23), and PCR duplicates were marked using Picard-tools. Broad peaks were called separately for each replicate with MACS3 using the --broad option (24). Normalized BigWigs were generated with BAMscale (25). We retained peaks with at least 50% reciprocal overlap with a peak in the other replicate and merged the full supported intervals from both replicates.

For the fetal-lung dataset and tumor-distant normal lung multiome dataset (GSE241468) (26), fragment files were processed using ArchR (27). Arrow files were generated with minimum TSS enrichment of 4 and at least 1,000 fragments per cell, followed by doublet identification and removal. Dimensionality reduction was performed using iterative latent semantic indexing (LSI), followed by graph-based clustering and UMAP visualization (28). Pseudobulk accessibility profiles were generated using published cell-type annotations, and reproducible peaks were identified using MACS3 (24). Peak sets were merged into a common genomic interval universe, and pseudobulk accessibility matrices were exported for downstream analysis with PeakSig.

We constructed TCGA ATAC-seq reference tracks from the GDC log₂-normalized insertion-count matrix for 562,709 predefined 501-bp regions in hg38 (5). Libraries were paired by tumor aliquot using the GDC identifier mapping table. For each library, the knee was the first point of maximum vertical distance below the chord joining the endpoints of the scaled rank–signal curve. We retained windows strictly above both replicate-specific knees, extended them by 501 bp on each side within chromosome bounds, and merged overlapping or adjacent intervals. This yielded 386 tracks across 23 cancer types. The 24 single-library aliquots were excluded. Source releases, access dates and database sizes are provided in **Supplementary Table S2**.

### BEDXP2 indexing

Reference BED files were converted into the binary BEDXP2 format. For each chromosome, the index stores fixed-width genomic bins, postings that link occupied bins to reference tracks, track-level interval counts and the original exact coordinates. A bin size of 500 bp was used for the collections analyzed here. The indexed universe comprises 6,176,550 bins across chromosomes 1–22, X and Y, without a separate gap or blacklist mask. BEDXP2 files were accessed through memory mapping so that only the required portions of an index needed to be loaded during a query.

### Interval search and enrichment statistics

PeakSig performs interval searches in two stages (**Supplementary Figure 1**). Query intervals are first converted into genomic bins and compared with chromosome-specific index postings to identify candidate reference tracks. Short query-bin lists are evaluated by binary search, whereas longer lists are processed using a merge scan over sorted bins. Candidate tracks are then subjected to exact interval refinement using the original query and reference coordinates. This produces exact counts of overlapping query intervals, reference intervals, interval pairs and bases, together with local and global overlap fractions and Jaccard similarity.

Reference Enrichment uses a right-tailed Fisher exact test on occupied 500-bp bins. The contingency table counts bins occupied by both sets, the query only, the reference track only, or neither. Tracks are ranked by −log□□(P) × log₂(OR), with a 0.5 pseudocount for the ranking odds ratio when needed. For each query, the web interface applies Benjamini–Hochberg correction to candidate tracks after the minimum occupied-bin filter and before display filters.

### Matrix construction and analytical workflows

PeakSig can generate a sparse locus-by-track matrix in which rows correspond to submitted intervals and columns to reference tracks. For each overlapping interval pair, the matrix can record binary overlap, the fraction of the query interval covered, Jaccard similarity, or the product of coverage and Jaccard similarity. For each locus and track, PeakSig retains the maximum pairwise score. Pairs without an overlap have value zero.

Reference Enrichment analyses each submitted interval file independently. Results are joined with track metadata and can be summarized or filtered by factor and available annotations.

For Pattern Enrichment, intervals from multiple BED files are merged to construct a non-overlapping consensus peak set. A binary peak-by-sample matrix records whether each consensus region overlaps a peak in each sample. Peak prevalence can be filtered before clustering. Available methods include k-means and hierarchical pattern discovery. In the current k-means workflow, distinct binary accessibility patterns are weighted by their numbers of loci. Up to 20k most prevalent patterns are used for fitting. Patterns omitted from fitting can be assigned by Jaccard similarity to fitted patterns. Each identified peak cluster is converted into an independent BED set and submitted to reference enrichment.

[Pseudo]bulk Profiling accepts an already processed quantitative peak-by-sample matrix. It provides exploratory filtering (mean signal and variance), clustering and visualization of continuous accessibility patterns. Due to the higher demand for clustering, up to 20k peaks with highest variance are used during clustering. As in Pattern Enrichment, resulting peak clusters are analyzed independently against the selected reference collection.

Epigenetic Context Explorer constructs a locus-by-track overlap matrix for coordinate sets such as candidate enhancers or disease-associated loci. In unsupervised mode, loci are clustered according to their co-localization profiles. In supervised mode, reference tracks are divided into target and background cohorts. For each locus, a 2 × 2 contingency table records the number of tracks with and without an overlap in each cohort. PeakSig computes the statistic χ² = Σ[(|O − E| − 0.5)² / max(E, 10□□)], where O and E are the observed and expected counts in each cell. P values are obtained from a χ² distribution with one degree of freedom and adjusted across tested loci using the Benjamini–Hochberg procedure. Loci with adjusted P < 0.05 are assigned to the cohort with the higher overlap fraction. All other loci are classified as not significant.

### Gene-centric and motif analyses

Gene-Centric Enrichment maps submitted gene symbols to GENCODE v49 coordinates (29). Users can analyze strand-aware promoter regions defined by configurable upstream and downstream distances or complete gene bodies with flanking regions. The background consists of all other indexed genes by default, or genes from a user-supplied list after excluding the target genes. The results table reports a two-sided Fisher exact test comparing exact interval overlap counts between target and background regions for reference tracks returned by both searches.

The optional motif overlay uses GimmeMotifs 0.18.4 (30), the JASPAR 2024 (31) CORE vertebrate collection and the indexed hg38 reference sequence. Both DNA strands are scanned. Short intervals can be extended symmetrically around their center to a default minimum width of 100 bp, whereas longer intervals are retained unchanged. Motif-specific thresholds are calibrated at a selected false-positive rate. This component reports motif presence and normalized best-match scores without performing a motif-enrichment test.

### Performance benchmarking

PeakSig was compared with GIGGLE (v0.6.3) (8) and BEDTools (v2.31.1) (7) using five tissue H3K27ac profiles containing approximately 60,000 peaks each and 1,000 transcription-factor reference tracks. Each query was repeated five times, and median runtime and maximum resident memory were recorded. Index construction time and storage were measured using 3,490 reference tracks.

We used BEDTools intersect as the reference for assessing exact-overlap concordance across five queries and 100 reference tracks, yielding 500 query–track comparisons. Matrix fidelity was assessed using 25,000 binary and Jaccard matrix cells. Single-cell throughput was measured using 5,000 accessibility profiles against 1,000 reference tracks, and multithreaded scaling was evaluated up to 16 threads. Benchmarks were run on Apple silicone [M4 Pro, 14-core CPU, 24Gb RAM, 2.5–4.5 GHz, macOS 27.0.1] and Linux based desktop [Intel Core i9-14900HX, up to 5.8 GHz, x86_64, Ubuntu 26.04] where databases were stored on SSDs.

## Results

### Inputs and analysis workflows

PeakSig analyses genomic intervals in human hg38 coordinates. Reference Enrichment accepts one or more BED-like files and analyses each separately. Gene-Centric Enrichment accepts gene symbols and converts them to promoter or gene-body intervals. Pattern Enrichment accepts multiple BED files or a binary peak-by-sample matrix, while [Pseudo]bulk Profiling accepts a processed quantitative peak-by-sample matrix. Epigenetic Context Explorer accepts a set of genomic loci and compares their overlaps across annotated reference tracks.

### Outputs and visualization

Reference Enrichment returns annotated, ranked reference tracks with overlap and enrichment statistics. Gene-Centric Enrichment also reports target-versus-background Fisher test results in its results table. Pattern Enrichment and [Pseudo]bulk Profiling return clustered heatmaps, downloadable cluster BED files and enrichment results for each cluster. Epigenetic Context Explorer returns a locus-by-track overlap matrix and locus groups from either unsupervised clustering or a supervised comparison of target and background track cohorts. Users can inspect the results in plots and download the underlying tables. Large heatmaps can be rasterized for display.

### Case study 1: regulatory-pattern discovery in lung cancer

We applied PeakSig Pattern Enrichment to replicate-supported TCGA ATAC-seq peak sets from lung adenocarcinoma (LUAD, n=22) and lung squamous cell carcinoma (LUSC, n=16) tumors. We constructed a binary matrix of consensus regions (n= 168,466 sites) by sample and retained regions detected in 10–24 samples (Min and Max Active Samples per Peak). The lower threshold removed sparsely detected regions, including singletons, and the upper threshold limited the contribution of broadly shared regions. We clustered the retained accessibility patterns using k-means with the number of prototypes set to two (**Figure 1A**). The regions assigned to each prototype were then analyzed separately for enrichment against reference tracks.

**Figure 1.**
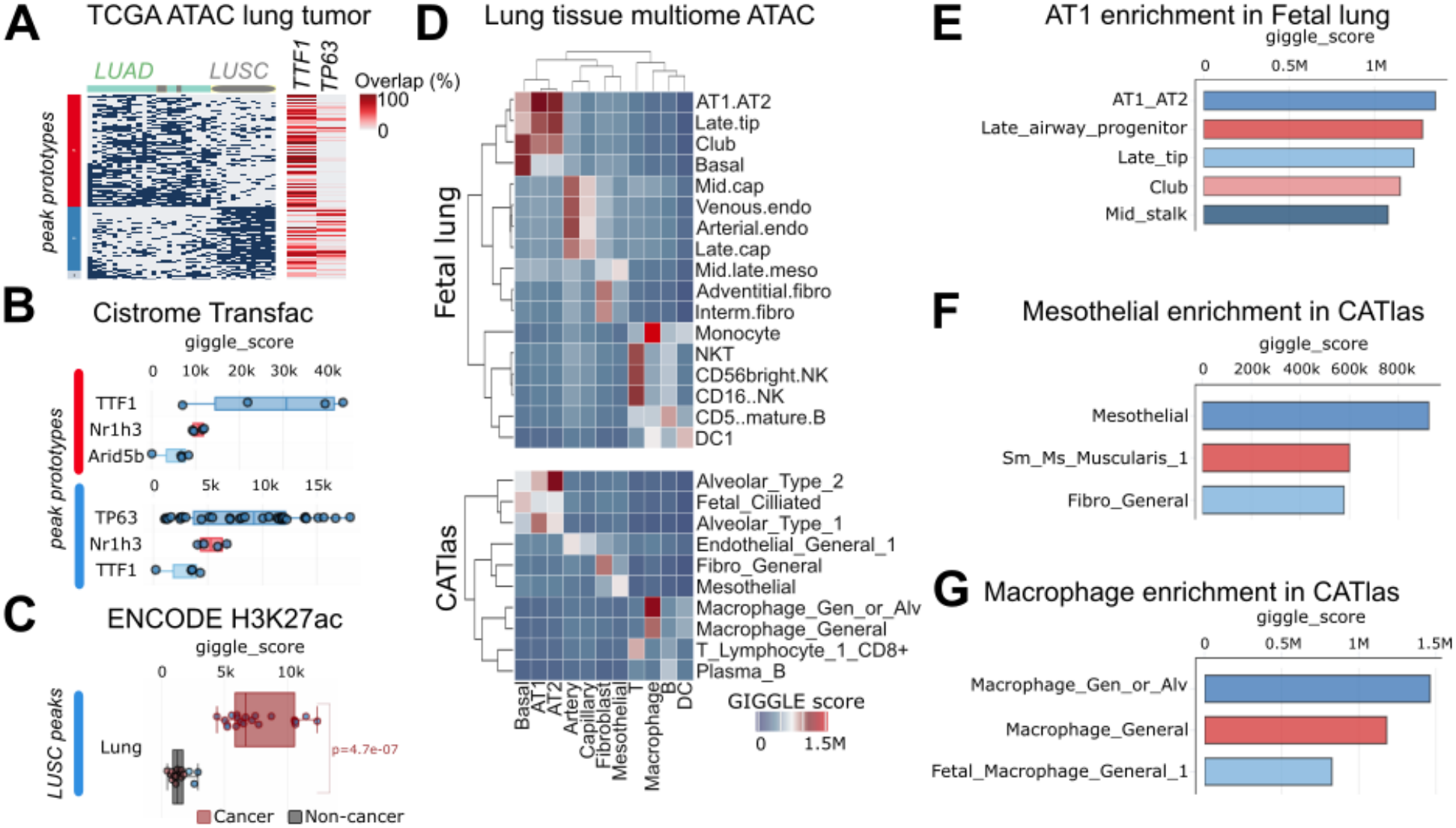
PeakSig identifies lung cancer-specific regulatory patterns and annotates scATAC-seq cell populations (Case studies 1 and 2). (A) Binary accessibility matrix generated using PeakSig’s Pattern Enrichment module (left), with corresponding Cistrome transcription factor (TF) overlap annotations (right). Unassigned peaks are grouped in the bottom peak cluster (light blue annotation). (B) Enrichment of Cistrome TF-binding profiles in lung adenocarcinoma (LUAD; red) and lung squamous cell carcinoma (LUSC; blue)-specific regulatory patterns. (C) Comparison of H3K27ac enrichment between cancer and non-cancer lung samples from ENCODE at LUSC-specific regulatory regions. (D) Heatmap of GIGGLE enrichment scores obtained by comparing tumor-distant normal human lung scATAC-seq pseudobulk cell-type peaks against fetal lung and CATlas reference datasets (TileSig). (E) Enrichment of alveolar type 1 (AT1) cell pseudobulk peaks in fetal lung reference populations. (F, G) Enrichment of mesothelial (F) and macrophage (G) pseudobulk peaks against CATlas cell-type annotations.

A lung-adenocarcinoma-associated pattern showed prominent enrichment for TTF1-related binding profiles (32), whereas a lung-squamous-cell-carcinoma-associated pattern was characterized by TP63-related enrichment (33) (**Figure 1B)**. Both transcription factors are established markers of their respective tumor types, supporting the biological relevance of the identified regulatory patterns. Their expression profiles across TCGA cancer types can be explored using PeakSig’s “TCGA Expression Explorer” (**Figure S2A**), while more detailed analyses of their prognostic associations can be performed using SurvSig (34). Furthermore, comparison with ENCODE H3K27ac datasets revealed greater enrichment of the LUSC-associated regulatory pattern in cancer-derived samples than in non-cancer samples (**Figure 1C**), consistent with increased activity of these regions in malignant contexts.

### Case study 2: annotation of lung cell-type-associated profiles

To assess whether chromatin accessibility profiles from labelled lung cell populations matched independently generated references, we analyzed 23 cell-type pseudobulk ATAC peak sets from tumor-distant normal human lung (GSE241468). We queried the fetal-lung and CATlas collections separately using PeakSig Reference Enrichment (combined sample table was downloaded using the “Download all sample tables” button). The heatmap shows GIGGLE scores for 11 manually selected query profiles spanning epithelial, vascular, stromal, and immune cell types (**Figure 1D**). For each query, we identified the three highest-scoring tracks in each reference collection (Fetal Lung and CATlas) and retained those with scores at least 95% of the highest score for that query and collection. Tracks retained for multiple queries were shown only once per collection.

The alveolar type 1 (AT1) query ranked the fetal-lung AT1/AT2 track highest, followed by late airway progenitor and late tip profiles (**Figure 1E**). In CATlas, the mesothelial query ranked the mesothelial reference highest, with lower scores for smooth-muscle and fibroblast profiles (**Figure 1F**). The macrophage query ranked the general or alveolar macrophage reference highest, followed by general and fetal macrophage profiles (**Figure 1G**). These examples show concordance with published cell-type labels alongside overlap with related reference populations.

### Case study 3: epigenetic-context analysis of prostate cancer-associated loci

We used PeakSig’s Epigenetic Context Explorer to analyze the 451 independent prostate cancer risk variants reported by Wang et al. (35). We resolved the rsIDs directly to 451 distinct hg38 loci using PeakSig’s dbSNP build 151 lookup (“rsID to BED conversion” or pasting directly the rsIDs to the Epigenetic Context Explorer). We grouped ENCODE H3K27ac tracks by “Organ”, using the “prostate gland” and “prostate epithelium” tracks as the target cohort and all other organ-annotated tracks as the background. PeakSig compared the fraction of overlapping tracks in the two cohorts for each locus and classified loci as target-enriched, background-enriched or not significant (**Figure 2A**). For the target-enriched loci, the summarized fraction of H3K27ac track overlaps by tissue annotation are in **Figure 2B** (which is available for background enriched and non-significant as well on the webserver).

**Figure 2.**
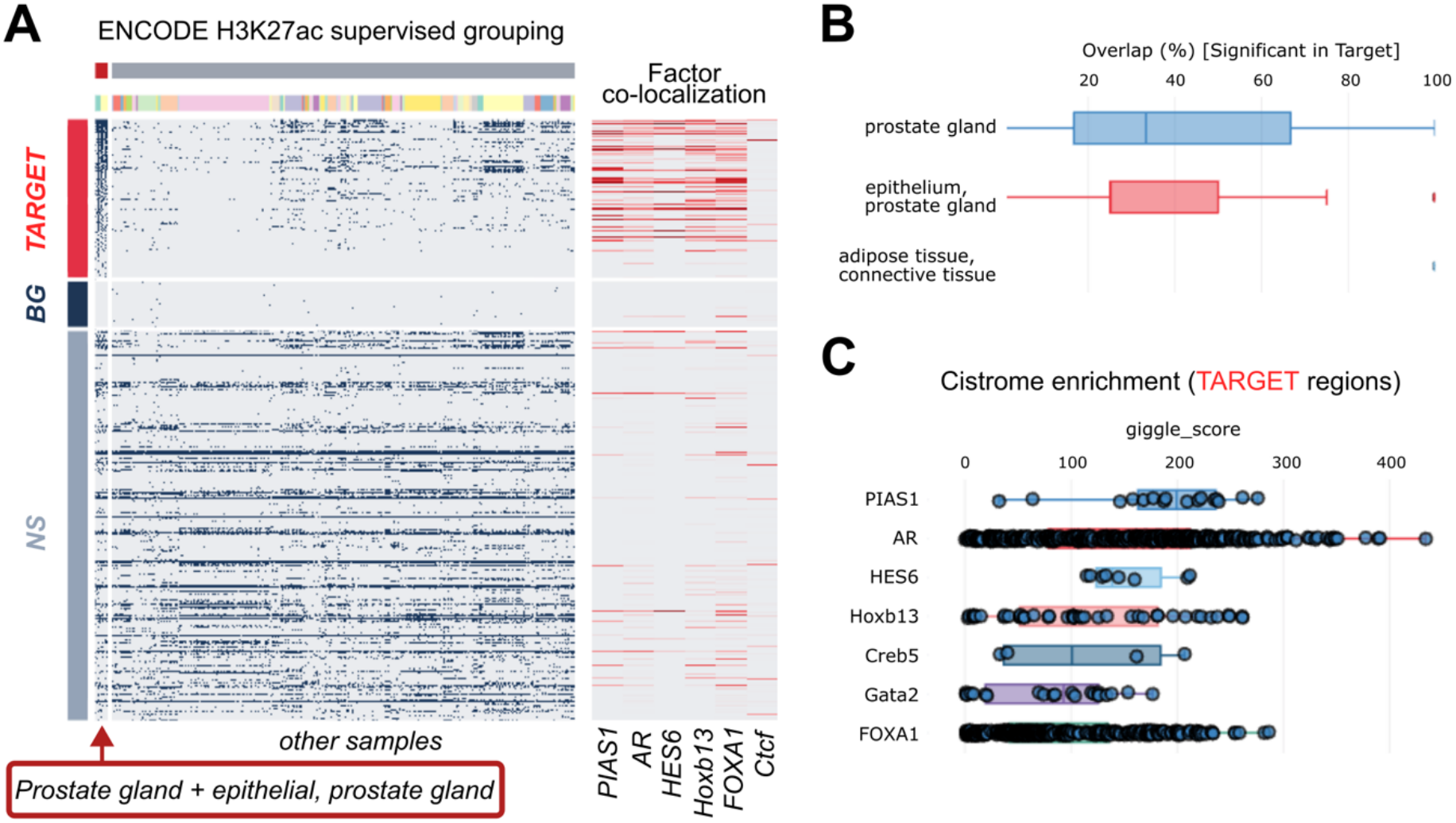
Epigenetic context of 451 prostate cancer risk loci. A) Binary overlaps with ENCODE H3K27ac tracks (left) and co-localisation with selected Cistrome transcription factor binding profiles (right). Loci are grouped as target-enriched (TARGET), background-enriched (BG) or not significant (NS). B) Boxplot demonstrating overlap frequency in top tissues for TARGET loci. C) Cistrome enrichment analysis of TARGET loci prioritised transcription factor binding profiles (co-localization frequency is shown in panel A of this figure).

Enrichment analysis of the target-associated loci using the Cistrome transcription factor database prioritized several factors relevant to prostate regulatory biology, including AR, HOXB13, FOXA1 and GATA2 (36), CREB5 (37) together with PIAS1, HES6. AR showed a broad distribution of high enrichment scores (**Figure 2C**). AR, GATA2, HOXB13 and FOXA1 had high expression levels in prostate cancer compared to other tumor types, where HOXB13 and FOXA1 expression was elevated compared to normal sample expression (TCGA Expression Explorer, **Figure S2B**).

Focused factor co-localization projected the selected factor tracks back onto the ordered locus landscape. This revealed that the aggregate factor enrichments were not uniformly distributed across all loci: some coordinates co-localized with several selected factors, whereas others showed more restricted signatures (**Figure 2A**, right side heatmap). We added Ctcf as a known factor not expected to be enriched in prostate risk loci. The workflow therefore progressed from tissue-level chromatin evidence to factor enrichment and finally to coordinate-level inspection within a consistent matrix representation.

### Computational performance and numerical validation

We benchmarked PeakSig against GIGGLE v0.6.3 (8) and BEDTools (7) using five tissue-specific H3K27ac query profiles containing approximately 60,000 peaks each, evaluated against 1,000 transcription factor ChIP-seq reference tracks. On macOS, PeakSig achieved a median query runtime of 0.35 s, compared with 2.48 s for GIGGLE and 6.74 s for BEDTools, corresponding to approximately 7-fold and 19-fold improvements, respectively. Similar performance advantages were observed on Linux, with median runtimes of 0.70 s, 5.10 s and 8.69 s, respectively. Numerical validation against BEDTools demonstrated 100% concordance in exact overlap counts across 500 query–track comparisons. Binary overlap matrices also showed complete concordance, with Jaccard similarity differences below 5 × 10□□ across 25,000 evaluated matrix entries.

PeakSig demonstrated faster index construction and a substantially smaller on-disk storage footprint than GIGGLE across the tested database sizes (**Figure S3**). Its compact BEDXP2 format also contributed to reduced memory requirements, with peak memory consumption approximately 35% of that observed for GIGGLE. Repeated queries using the same reference database showed only modest improvements in execution time due to operating system caching, indicating limited dependence on cache retention. Finally, multithreaded benchmarking demonstrated effective parallelization, where performance gains showed diminishing returns beyond eight threads on both macOS and Linux.

## Discussion

PeakSig links aggregate enrichment results to the individual loci and reference tracks that support them within one annotation-aware interface. Compared with interval-search tools and existing enrichment servers (**Supplementary Table S1**), it differs in combining multi-sample pattern discovery, target-versus-background locus analysis and projection of selected factor tracks onto the same locus matrix. Across the tested workloads and platforms, median query times against 1,000 reference tracks remained below one second, which is compatible with interactive analysis.

The three applications illustrate complementary capabilities, namely pattern discovery and annotation across lung adenocarcinoma and lung squamous cell carcinoma samples, comparison of cell-type-associated accessibility in normal lung with independently generated atlases, and prioritization of prostate cancer risk loci by tissue context followed by factor co-localization. Recovery of established associations supports the biological plausibility of the annotations obtained in these examples, but does not establish general predictive performance.

Several limitations apply to interpretation. Reference-based annotation depends on the coverage, composition and quality of the underlying collections. Tissues, cell types and factors are unevenly represented, and absence of overlap may therefore reflect missing reference data. Tracks derived from the same donor, cell line or study can be correlated, and collections may include overlapping experiments, potentially increasing the apparent support for particular factors or tissues in both enrichment rankings and supervised locus analysis. Overlap metrics are exact at the coordinate level, whereas enrichment scores are computed on 500-bp genomic bins against a genome-wide background and depend on bin size, background definition and reference composition. These scores are used to rank reference tracks. Accessibility patterns additionally depend on cohort composition, peak-prevalence filters and clustering parameters, and risk loci were analyzed as lead-variant positions without linkage-disequilibrium expansion. Overlap with factor-binding profiles supports association, whereas causal regulation, simultaneous occupancy and target-gene assignment require additional evidence.

By providing downloadable genomic regions and locus-by-track overlap matrices, PeakSig facilitates downstream analyses, including validation in independent datasets, investigation of tissue specificity and selection of candidate regulatory regions for experimental follow-up.

## Author contributions

Author contributions statement: Alexandra Benő (Conceptualization, Methodology, Web Server Implementation, Writing), Kolos Nemes (Web Server Implementation, Writing, Data curation), Nada Orsulics (Methodology), Bence Gatyás (Methodology, Visualization), Petronella Topolcsányi (Data curation, Writing), Éva Magó (Data curation, Writing), Nikolett Szabó (Data curation, Writing), András Vágner (Investigation), Gabriella Mihalekné Fűr (Data curation, Writing), Sándor Spisák (Data curation, Methodology, Writing), Lőrinc Pongor (Conceptualization, Methodology, Web Server Implementation, Software, Writing, Supervision, Funding Acquisition).

## Acknowledgements

The study utilized the high-performance computer capabilities of the PULI HPC cluster at HCEMM. The authors used ChatGPT model GPT-6 (OpenAI) to assist with phrasing and language refinement during manuscript preparation. All scientific content, data analysis, figure creation, and the initial manuscript draft were carried out by the authors, who also thoroughly reviewed and revised all text.

## Data availability

Generated BED files for the TCGA-ATAC, NCI60, SCLC cell line and fetal lung datasets are available to download from the Zenodo (https://zenodo.org/records/24687467). The Cistrome, ENCODE and CATlas data are available at their appropriate repository.

## Code availability

The server is freely available at https://peaksig.hcemm.eu/. PeakSig tool is available at (https://github.com/HCEMM/PeakSig), the web app is available at (https://github.com/HCEMM/PeakSig-web)

## Supplementary figures legends

**Supplementary Figure 1.**
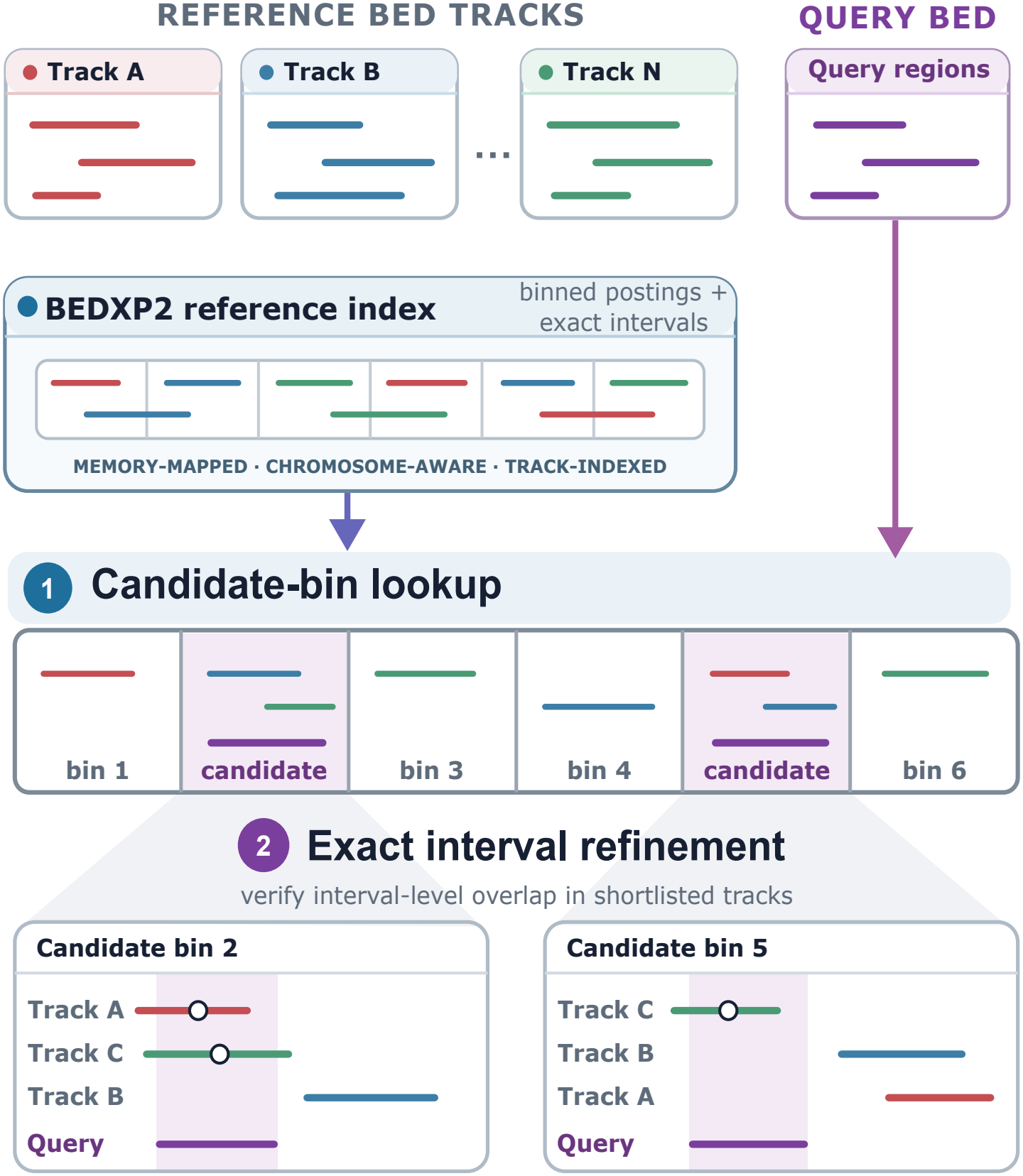
Overview of PeakSig algorithm.

**Supplementary Figure 2.**
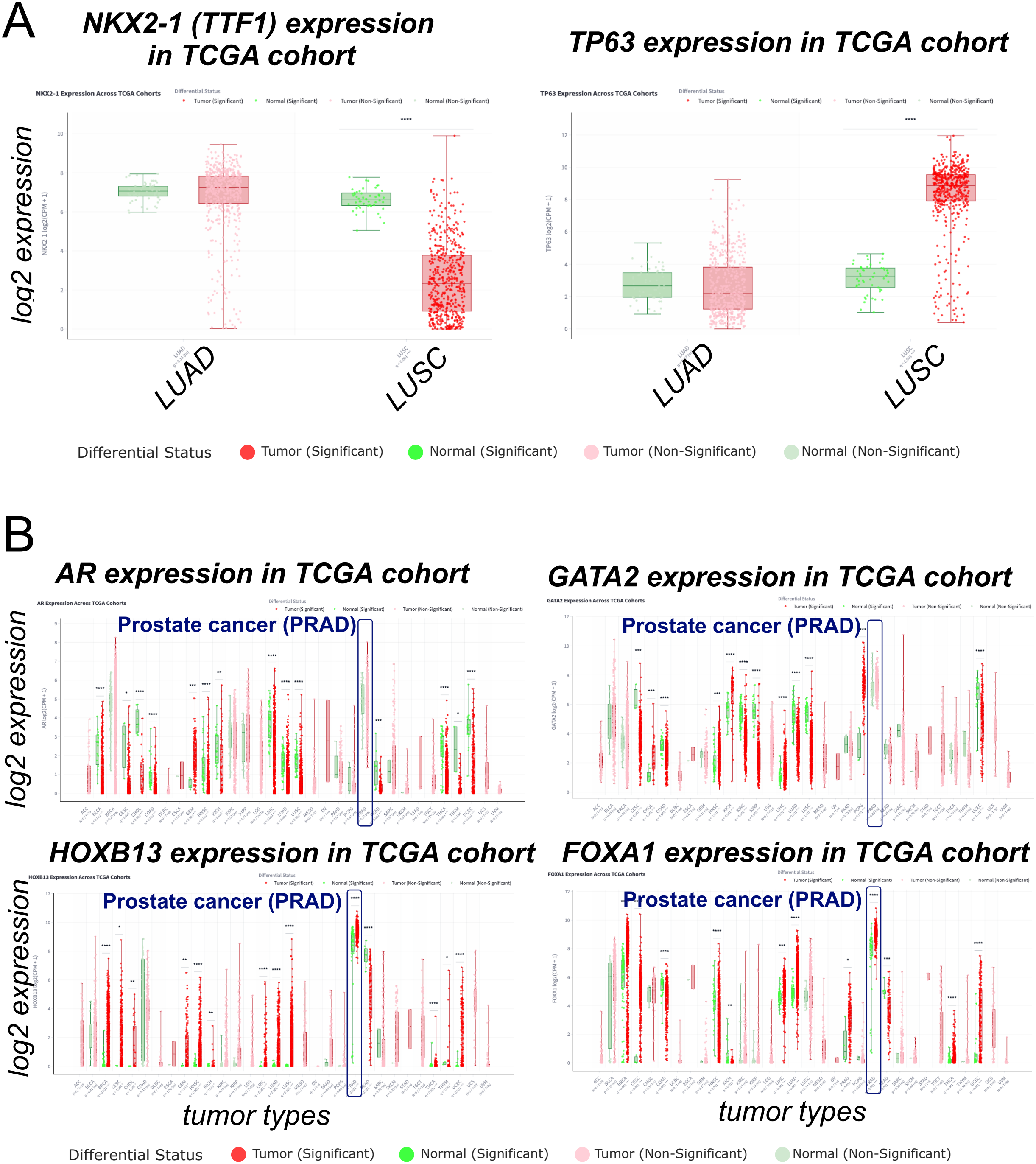
Expression profiles of lung and prostate cancer-associated transcription factors across TCGA cohorts. **(A)** Expression of NKX2-1 (TTF1) and TP63 in lung adenocarcinoma (LUAD) and lung squamous cell carcinoma (LUSC) samples, respectively, visualized using PeakSig’s TCGA Expression Explorer. Boxplots show log2-transformed gene expression levels in tumor and normal tissues, with individual samples represented as points. **(B)** Pan-cancer expression profiles of AR, GATA2, HOXB13 and FOXA1 across TCGA tumor types, highlighting the prostate adenocarcinoma (PRAD) cohort. Expression values are shown on a log2 scale. In both panels, colors distinguish tumor and normal samples and indicate the statistical significance of differential expression between the two groups, as determined by the TCGA Expression Explorer.

**Supplementary Figure 3.**
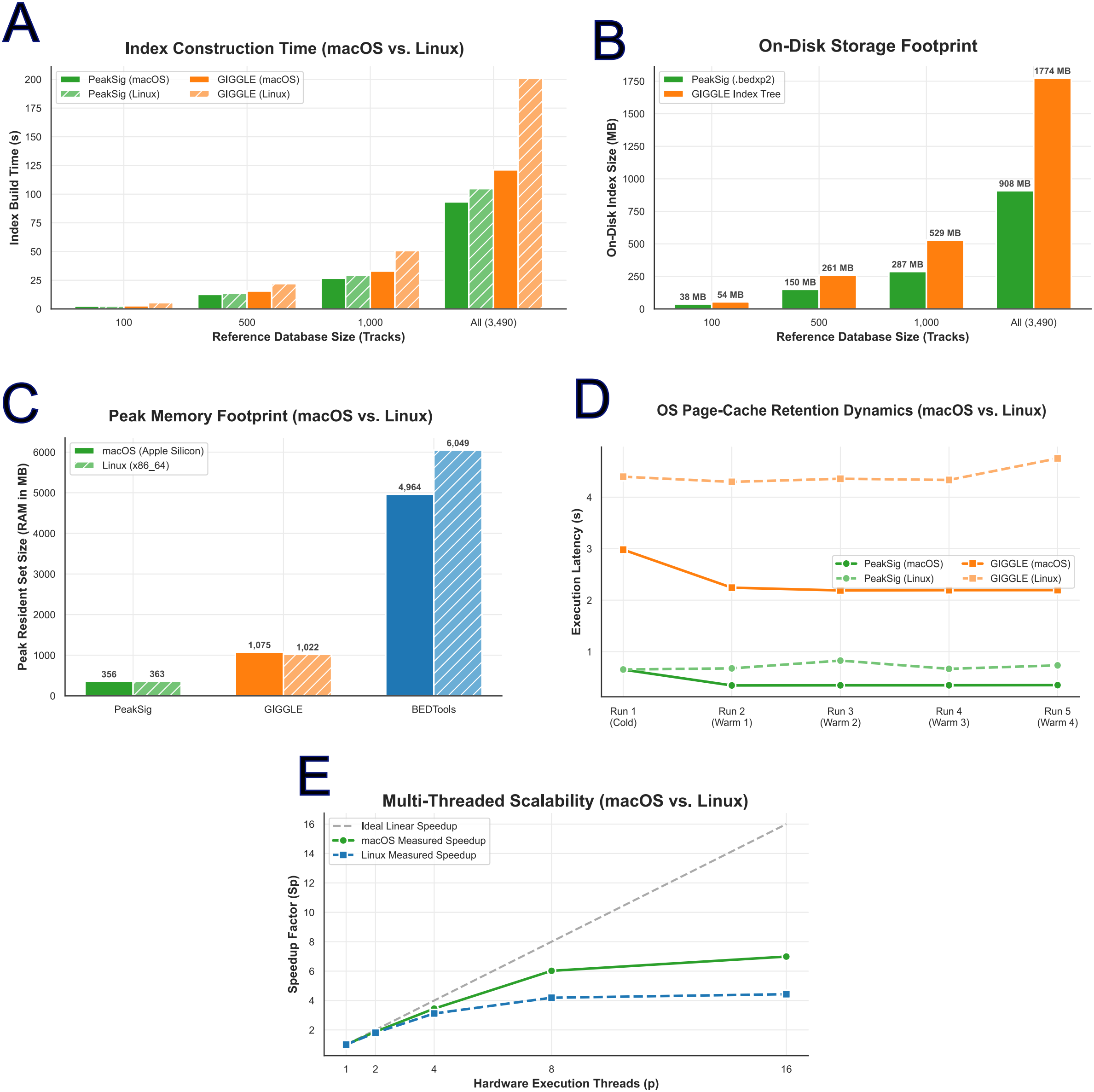
Performance benchmarking of PeakSig against GIGGLE and BEDTools across macOS and Linux platforms. (A) Index construction times for PeakSig and GIGGLE using reference databases containing 100, 500, 1,000 and 3,490 transcription factor ChIP-seq datasets on macOS (solid bars) and Linux (hatched bars). (B) On-disk storage requirements of PeakSig’s BEDXP2 index compared with the GIGGLE index tree across increasing reference database sizes. (C) Peak resident memory usage during genomic interval analysis with PeakSig, GIGGLE and BEDTools on macOS and Linux. (D) Effects of operating system page caching on query execution times across five consecutive runs using the same reference database, comparing the initial cold-cache run with four subsequent warm-cache runs. (E) Multithreaded scalability of PeakSig on macOS and Linux, showing measured speedup relative to single-threaded execution with 1, 2, 4, 8 and 16 threads. The dashed grey line indicates ideal linear scaling. Performance improvements showed diminishing returns beyond eight threads on both platforms.

## Supplementary table legends

**Supplementary Table S1.** Comparison of PeakSig with selected genomic-region analysis tools.

**Supplementary Table S2.** PeakSig reference data sources

